# How stride number affects statistical precision and within session test–retest reliability of metrics characterizing the stabilization of walking

**DOI:** 10.64898/2026.12.10.772797

**Authors:** Yaqi Li, Sjoerd M. Bruijn, Moira van Leeuwen, Ashwini Sansare, Jaap H. van Dieën

**Affiliations:** 1 Department of Human Movement Science, Vrije Universiteit Amsterdam, Amsterdam Movement Sciences, Amsterdam, Netherlands; 2 Department of Neurology, University Hospital Schleswig-Holstein and Kiel University, Kiel, Germany; 3 Department of Kinesiology and Sport Management, Texas A&M University, College Station, Texas, United States of America

**Keywords:** Foot placement, Ground reaction force, Balance control, Reliability, Statistical precision, Gait

## Abstract

Stabilization of walking is achieved by coordinating the center of mass and the base of support. Metrics derived from models predicting foot placement and ground reaction forces characterize the stabilization of walking. We aimed to quantify the precision and reliability of both models as a function of the number of strides. 14 healthy participants completed three treadmill walking trials at three walking speeds within one day. Monte Carlo Simulations, with 100 repetitions, were conducted by randomly selecting different numbers of inconsecutive strides without replacement. Results showed the precision and reliability increased as the stride number increased. For the foot placement model, all metrics (*R*^2^, CoM position gain, CoM velocity gain and RMSE) plateaued from 50 strides. While intraclass coefficient (ICC) showed poor to moderate reliability, *R*^2^, CoM position gain and RMSE exhibited low coefficients of variation (CoV) (<20%) in both directions. For the ground reaction force model, all metrics (*R*^2^, *XCoM* gain, delay and RMSE) plateaued from 50 strides. CoV values were below 15% for *XCoM* gain, delay, and RMSE in the mediolateral direction, and below 23% for *XCoM* gain and RMSE in the anteroposterior direction. ICC ranged from poor to excellent, while RMSE showed good to excellent reliability in both directions. Both models showed decreasing and relatively low standard measurement error with increasing stride number. Our results provide practical guidance on stride sample size selection when applying the foot placement and ground reaction force models while highlighting the need to consider the choice of metrics and their intended applications.

## Introduction

To maintain an upright posture while walking, humans need to control the center of mass (CoM), located approximately one meter above the ground, over a remarkably small base of support. Stabilization can be achieved by both passive and active mechanisms (Kuo, 1999 ; Bauby and Kuo, 2000 ; Donelan et al., 2004 ; Collins et al., 2005). Passive mechanisms in part depend on stiffness and damping of human joints and inertia of body segments (Winter et al., 1998), which are relatively constant, although joint stiffness and damping can be pro-actively tuned through muscle co-contraction (Hogan, 1984). Active mechanisms depend on time-varying, reactive modulation of muscle activity driven by the neural system, based on sensory information, a process referred to as feedback control. In the anteroposterior direction, passive mechanisms contribute strongly to stability, whereas mediolateral stability relies more on active control (Bauby and Kuo, 2000).

The base of support during walking shifts with every step and its location is updated by placement of the leading foot relative to the trailing or stance foot. Previous studies have found a linear relationship between the CoM state (position and velocity) during the swing phase and foot placement at the end of the swing phase (Hurt et al., 2010 ; Wang and Srinivasan, 2014 ; Arvin et al., 2018 ; van Leeuwen et al., 2020). This suggests that foot placement is adjusted in relation to the CoM state, to control the relation between the CoM and base of support by adjusting the new base of support to any deviation in CoM state. However, foot placement is not a direct determinant of the ground reaction force and resulting CoM acceleration (van Dieen et al., 2026). Therefore, a ground reaction force control model was proposed to predict the horizontal ground reaction force by the CoM state during walking (van Dieen et al., 2024). It assumes that deviations of the CoM state can be corrected by accelerations in the opposite direction which occur with delay. The corrective accelerations are reflected in the ground reaction force. Previous studies found a negative linear relationship between CoM state and ground reaction force. These complementary approaches characterize two aspects of stabilization: how CoM state informs subsequent foot placement, and how CoM state relates to subsequent corrective ground-reaction forces. The CoM state can be represented by two metrics, position and velocity of the CoM (Geng et al., 2026), or simplified into the control of a single variable, the extrapolated center of mass (*XCoM*) (Hof et al., 2005 ; Hof, 2008 ; van Dieen et al., 2024), which limits the number of metrics to be estimated.

Stabilization metrics, derived from the foot placement model and ground reaction force control model described above have been used to characterize stabilization of walking in various contexts, such as in steady-state walking (Lang et al., 2026 ; van Dieen et al., 2026 ; van Leeuwen et al., 2020 ; Reimann and Bruijn, 2024), in walking with sensory perturbations (Li et al., 2025 ; Li et al., 2026 ; Arvin et al., 2018) and in different populations (Biere et al., 2025 ; Dean and Kautz, 2015 ; Lang et al., 2025 ; van Leeuwen et al., 2026). However, for proper design of future experiments, information on statistical precision and reliability of the estimated metrics is needed. Partial information is available. A study from Biere et al. (2025) assessed the test-retest reliability of the foot placement model in both healthy adults and people with reduced walking stability due to a neurological disorder. Stimpson et al. (2018) evaluated the change of goodness of fit of the foot placement model as a function of the number of strides analysed, but in the mediolateral direction only. It remains unclear how much data, particular how many strides per participant, are required to obtain robust metrics, including the coefficient of determination (*R*^2^), gains and root mean squared errors (RMSE), for both the foot placement and ground reaction force control model.

The main objective of this study was therefore to establish the precision and reliability of metrics derived from the foot placement and ground reaction force models as a function of the number of strides analysed in healthy adults. As gait variability is affected by walking speed, and these models are fitted to the variability that is present in walking, we also included three different walking speeds in this study. To achieve this, we used a Monte Carlo simulation, involving repeated sampling from experimental data to evaluate how the numbers of strides affect the precision and reliability of the metrics.

## Methods

### Participants

Fourteen healthy young individuals (7 males, 7 females, age: 30.3 ± 5.0, height: 1.72 ± 0.11 m, body mass: 66.14 ± 13.19 kg) were enrolled in this study. All participants reported to be free of neurological or musculoskeletal disorders that could negatively affect their walking stability or performance. Ethical approval was obtained from the ethics committee of the Faculty of Behavioral and Movement Sciences at Vrije Universiteit Amsterdam (VCWE). All procedures conformed to the Declaration of Helsinki and participants signed informed consent before participation.

### Instruments

Full body kinematic data were collected by a motion capture system sampling at 50 samples/sec (Optotrak, Northern Digital, Waterloo ON, Canada). Clusters of three markers were affixed to the participant’s bodies at the following locations: the back of head, the trunk at the level of T6, the lateral sides of both upper arms and lower arms, the sacrum at the level of S2, the lateral sides of both thighs and shanks, and the posterior surfaces of both heels. Ground reaction forces were recorded at 200 samples/second by force plates in a split-belt treadmill (ForceLink b.v., Culemborg, the Netherlands).

### Procedures

Participants had 5 min familiarization time to practice walking on a treadmill. During the formal experiment, participants were instructed to perform different walking tasks on the treadmill. For this study, we selected three different walking speeds (slow: 1.0 m/s, medium: 1.4 m/s, and fast: 1.8 m/s) for analysis. For each speed, we collected a minimum of 100 strides for each walking trial. Three repeated walking trials were collected for each speed. A 5-minute seated rest was provided between trials.

### Data analysis

The ground reaction force data were down sampled to 50 Hz, to align with the kinematic data. Gait events were calculated based on the center of pressure (Roerdink et al., 2008). The whole-body CoM was calculated by combining the CoM of 13 segments (Kingma et al., 1996). Ground reaction force and kinematic data were low-pass filtered at 10Hz (2nd order bidirectional Butterworth filter). CoM velocity was calculated as the time derivative of the CoM position. Cook’s distance which was obtained from fitted models was used to identify potentially influential strides. Strides with a Cook’s distance greater than 1 were subsequently inspected visually. Those with distorted trajectory were excluded from later analyses.

### Foot placement model

This model links the variance in foot placement to the variance in CoM position and velocity during the preceding swing phase (van Leeuwen et al., 2020 ; Wang and Srinivasan, 2014 ; Arvin et al., 2018) as:

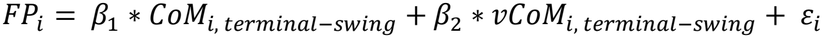

with foot placement being foot placement of the leading leg (*FP*) at step *i* and *CoM_i_*_, *terminal*−*swing*_ being the position of the CoM at terminal swing phase relative to the trailing foot’s position on the ground, and *vCoM_i_*_, *terminal*−*swing*_ referring to the velocity of the CoM at terminal swing phase. *β*_1_ and *β*_2_ are regression coefficients which can be interpreted as foot placement control gains (Reimann and Bruijn, 2024). *ε_i_* is the residual error for every step. The foot placement was derived from the mean position during mid stance phase, which was calculated between 15% and 45% of the gait cycle. In this model, foot placement as well as *CoM* position were represented relative to the position of the other foot and subsequently all metrics were zero-centered by subtracting the mean value over strides.

The metrics of the model were *R*^2^, CoM position gain, CoM velocity gain, and root mean square error (RMSE), all in mediolateral and anteroposterior directions.

### Ground reaction force model

The CoM state was described by the *XCoM* based on the inverted pendulum model (van Dieen et al., 2024 ; Hof et al., 2005 ; Hof, 2008) and calculated according to Hof et al. (2005).

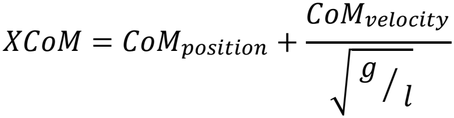

with *g* representing the magnitude of gravitational acceleration, and *l* representing length of the inverted pendulum, which was estimated as the average value of the CoM vertical position during walking.

We time-normalized the ground reaction force and *XCoM* into gait cycles. In each gait cycle, we re-referenced the *XCoM* to the position of the left foot at stance phase. The re-referenced *XCoM* was denoted as *XCoM*′. To predict the ground reaction force in the anteroposterior direction, all input data including *XCoM*, *CoM_position_*, *CoM_velocity_*, and left and right foot positions were corrected by adding the (integral of) treadmill speed. The model predicts the horizontal ground reaction force (*GRF*) at right foot stance phase *j* which is from 51% to 100% of the gait cycle, based on *XCoM*′ with a delay *δ* that we initially allowed to range from 1% to 50% of the gait cycle. The optimal delay was selected as the value of *δ* yielding the minimum averaged gain across all phases in the gait cycle in each measurement separately. The ground reaction force model is defined as:

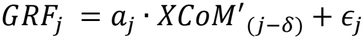

with *j* representing the phase (the percentage of gait cycle). *δ* is the estimated delay (the percentage of gait cycle) at which the feedback response becomes apparent.

*a_j_* represents the *XCoM* control gain. *ε_j_* represents the residual error. The ground reaction force model was fitted using linear regression.

Since similar predictions of the ground reaction force were found when defining strides based on left or right heel strikes (van Dieen et al., 2024), we only present the results based on left heel strikes.

The metrics of the model were phase-dependent *R*^2^, phase-dependent *XCoM* gain, delay, and the RMSE over the half gait cycle, all in mediolateral and anteroposterior directions.

### Monte Carlo simulation and statistics

To assess the robustness of the stabilization models for different numbers of strides, the models were repeatedly fit using subsets of different sample sizes by a Monte Carlo simulation without replacement. For each walking speed, we randomly selected inconsecutive strides without replacement from three repeated walking trials. Subset sizes ranged from 10 to 100 with increments of 5 strides. For each subset size, random selection and model fitting were repeated 100 times.

We evaluated the statistical precision of the two models by providing the averaged model metrics across repetitions and the coefficient of variation (CoV) for each sample size. CoV was defined as the standard deviation over repetitions normalized to the mean. For the ground reaction force model, the averaged R² and standard deviation were then calculated across the gait cycle from 51% to 100%. The average and standard deviation of the *XCoM* gain were calculated across the phases for which the ground reaction force model was significant and the gain was negative. For graphical representation, all the metrics were averaged across participants.

We assessed the test-retest reliability of metrics of the stabilization models at each walking speed by Monte Carlo simulation as well. Unlike the statistical precision evaluation, Monte Carlo simulation was applied in each walking trial separately for test-retest reliability analysis. Therefore, the maximum sample size was constrained by the number of available strides in each trial. As there were less than 100 strides after data screen in some walking trials, sample sizes in test-retest reliability analysis were adjusted by ranging from 10 to 90 with increments of 5 strides. For each subset size, random selection and model fitting were repeated 100 times.

We evaluated relative and absolute reliability of all metrics by providing intraclass correlation coefficient (ICC) and standard measurement error (SEM). For ICC, we used an absolute agreement, two-way mixed-effects, and single-measurement intraclass correlation coefficient (ICC(3,1)). ICC were calculated separately for each simulation.

Fisher transformation was applied to ICC values before averaging over simulations for each sample size and the values were transformed back afterwards. With regard to the ICC of metrics in the ground reaction force model, we present average ICC value across the gait cycle from 51% to 100% within participant for each stride number when presenting the results of *R*^2^, delay and RMSE. For *XCoM* gain, we used the same procedure as described above, selecting the phases when the model was significant and the gain was negative and averaging *XCoM* gain over these phases. ICC values were interpreted as poor (< 0.5), moderate (0.5-0.75), good (0.75-0.9), and excellent (≥ 0.9). Higher ICC values indicate greater consistency and agreement among repeated measurements. SEM was calculated as the square root of the residual mean square error from the ANOVA model. Plateauing of the CoV and SEM curves with the increase in stride number was visually assessed.

All analyses were performed in Matlab (R2023a, The Mathworks Inc., Natick, MA).

## Results

All metrics showed similar patterns of change as a function of stride number for the two directions. Therefore, figures for the anteroposterior direction are provided in the Supplementary Materials.

### Statistical precision of the foot placement model metrics

In both directions, for all walking speeds, the mean value of *R*^2^, CoM position gain and CoM velocity gain remained relatively consistent with a change in number of strides analysed (**Figures 1 and S2**). The RMSE increased slightly with increasing number of strides at first and became more or less constant after 40 strides.

The CoV of all the metrics decreased with increasing number of strides. The decrease in CoV became small from approximately 50 strides for all metrics. The CoV for all metrics at 50 strides and for both directions are listed in **Table 1**. CoV for all sample sizes was displayed in **Table S1**.

**Figure 1.**
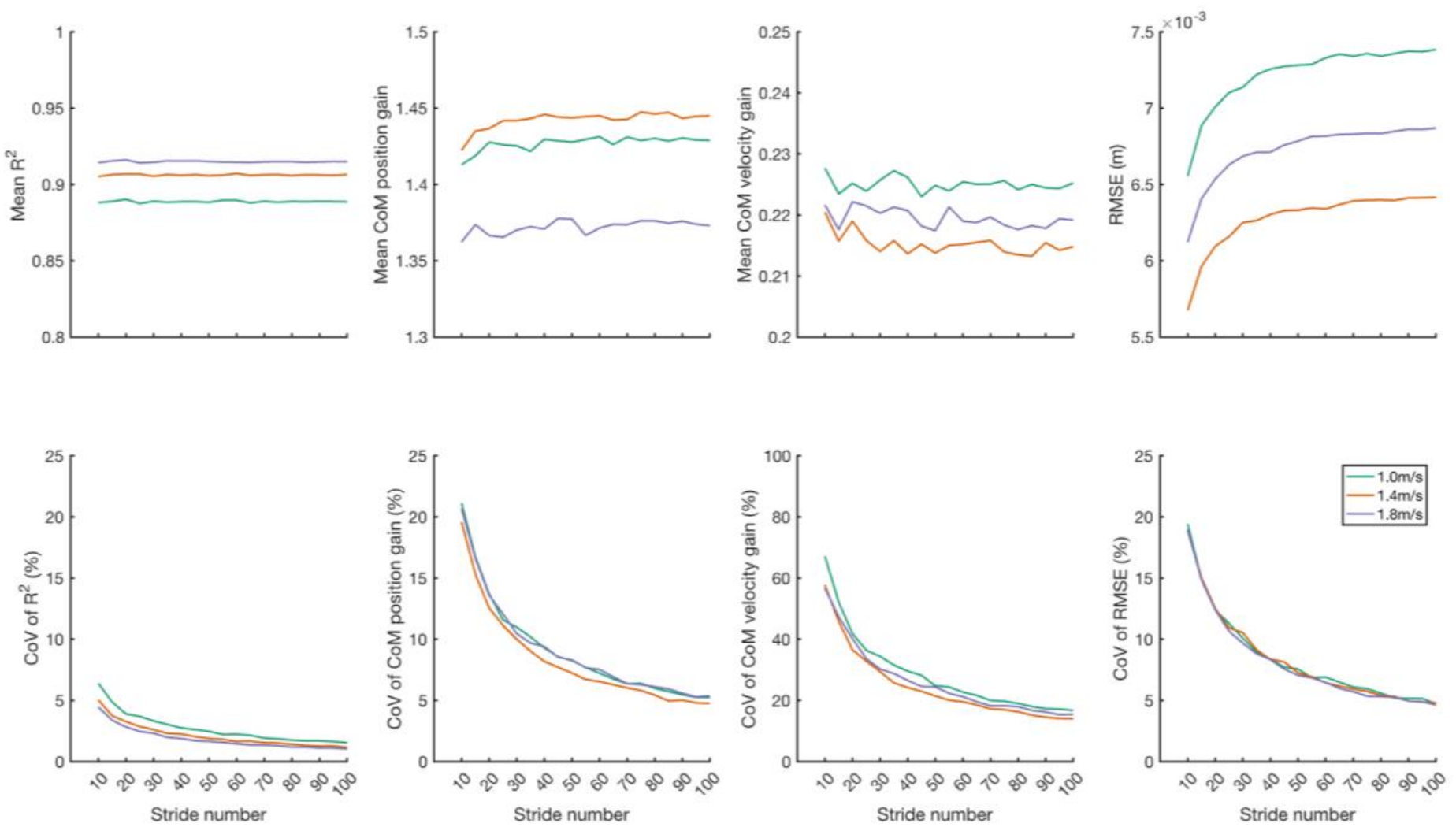
Statistical precision of the foot placement model metrics in the mediolateral direction, including *R*^2^, CoM position gain, CoM velocity gain and RMSE as a function of the number of strides analysed for the three walking speeds, expressed as mean model metrics and their corresponding coefficient of variation (CoV).

**Table 1.** Coefficient of variation (CoV) for foot placement model metrics including *R*^2^, CoM position gain, CoM velocity gain and RMSE when using 50 strides in both mediolateral and anteroposterior directions.

|  | Slow | Medium | Fast |
|---|---|---|---|
| ***Mediolateral direction*** |  |  |  |
| *R*<sup>2</sup> CoV (%) | 2.48 | 1.89 | 1.66 |
| CoM position gain CoV (%) | 8.26 | 7.24 | 8.31 |
| CoM velocity gain CoV (%) | 24.80 | 21.45 | 24.44 |
| RMSE CoV (%) | 7.56 | 7.26 | 7.06 |
| ***Anteroposterior direction*** |  |  |  |
| *R*<sup>2</sup> CoV (%) | 7.67 | 8.62 | 9.71 |
| CoM position gain CoV (%) | 13.89 | 16.68 | 19.89 |
| CoM velocity gain CoV (%) | 25.47 | 27.70 | 31.79 |
| RMSE CoV (%) | 8.11 | 7.35 | 10.22 |

### Reliability of the foot placement model metrics

In both directions and at all walking speeds, the reliability of the model metrics increased as the number of strides increased. However, the results varied by outcome and direction; some measures remained poor reliability at our maximum stride number. The absolute measurement error of the model metrics decreased as the number of strides increased (**Figure 2**).

In the mediolateral direction, the ICC of R² reached 0.5, interpreted as moderate reliability, at 50 strides at all walking speeds. The CoM position gain showed moderate reliability from 85 strides onwards at slow walking speed. While it showed poor reliability at medium and fast walking speeds even at 90 strides (medium: *ICC*_90_ = 0.30; fast: *ICC*_90_ = 0.43), which was our maximum sample size. The CoM velocity gain showed moderate reliability at 85 and 45 strides in slow and fast walking, respectively. It remained poor up to 90 strides at the medium walking speed (*ICC*_90_ = 0.47). The RMSE showed moderate reliability at 25 strides in slow walking. However, reliability remained poor up to 90 strides at the medium walking (*ICC*_90_ = 0.41) and fast walking speeds (*ICC*_90_ = 0.49).

In the anteroposterior direction, the R² reached moderate reliability at 80 strides for slow walking speed, while reliability remained poor at 90 strides at both medium (*ICC*_90_ = 0.28) and fast walking speeds (*ICC*_90_ = 0.23). Reliability of both CoM position (slow: *ICC*_90_ = 0.27; medium: *ICC*_90_ = 0.28; fast: *ICC*_90_ = 0.26) and CoM velocity gains (slow: *ICC*_90_ = 0.27; medium: *ICC*_90_ = 0.11; fast: *ICC*_90_ = 0.24) remained poor at all walking speeds even at 90 strides. The RMSE, presented moderate reliability at 50 strides at the medium walking speed. However, reliability remained poor during slow and fast walking up to 90 strides (slow: *ICC*_90_ = 0.35; fast: *ICC*_90_ = 0.23).

The SEM of all the metrics in both directions decreased as the number of strides analysed increased. In the mediolateral direction, the decrease of SEM became limited from 50 strides onwards for *R*^2^, CoM position gain, and RMSE. For the CoM velocity gain, the decrease of SEM became limited from 70 strides. In the anteroposterior direction, the decrease of SEM in *R*^2^ and RMSE became limited from 50 strides, while from 70 strides, the decrease became limited for CoM position and velocity gains.

**Figure 2.**
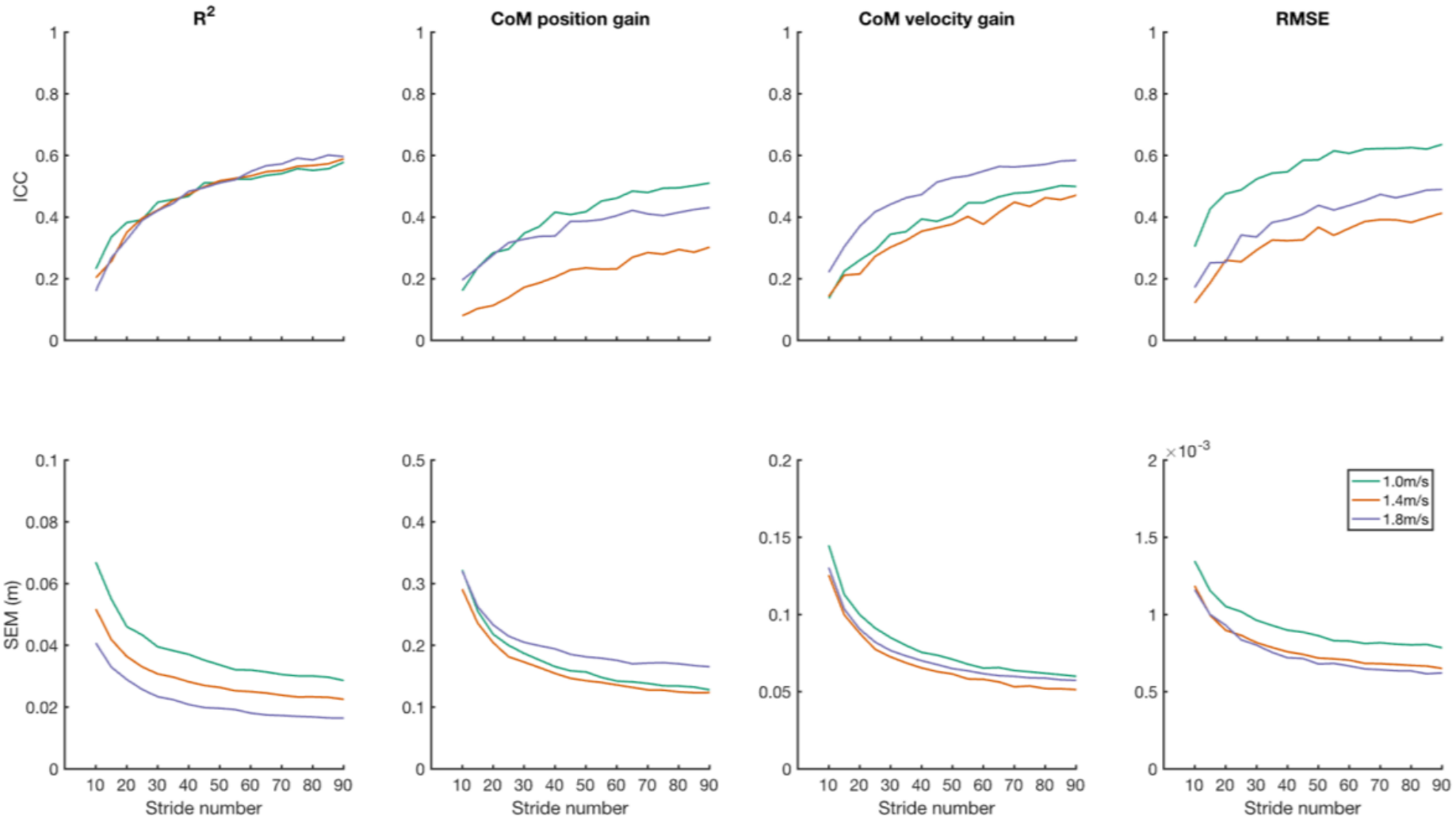
Reliability of the foot placement model metrics in the mediolateral direction, including *R*^2^, CoM position gain, CoM velocity gain and RMSE as a function of number of strides analysed for the three walking speeds, expressed as intraclass correlation coefficients (ICC) and standard errors of measurement (SEM).

### Statistical precision of the ground reaction force model metrics

In both directions, for all walking speeds, both the mean and CoV of each decreased with increasing stride number (**Figures 3 and S5**).

Specifically, the mean *R*^2^ decreased slightly with increasing number of strides at first and was approximately constant after 30 strides in the mediolateral and 40 strides in the anteroposterior direction. In the mediolateral direction, the mean *XCoM* gain became dramatically less negative as the stride number increased and became approximately constant after 80 strides. In contrast, in the anteroposterior direction, the magnitude of the gain decreased gradually, slowed after 40 strides, while a slight upward trend persisted up to 100 strides. In the mediolateral direction, the mean delay fluctuated around a relatively constant level, ranging from 46% to 49%. In the anteroposterior direction, the mean delay fluctuated around 36% gait cycle at slow and fast speeds. At medium walking speeds, the delay decreased with an increase in stride number at first and reached a plateau at 29% gait cycle from 50 strides. The mean RMSE slightly increased with an increase in stride number and remained constant from 40 strides onwards in both directions.

The CoV of all the metrics decreased with increasing number of strides. The decrease in CoV became limited from approximately 50 strides for *XCoM* gain, delay for the mediolateral direction and RMSE. However, the CoV of *R*^2^ in both directions and delay for the anteroposterior direction showed a decreasing trend up to 100 strides. The CoV at 50 strides for *XCoM* gain, delay (mediolateral) and RMSE, and *R*^2^ and delay (anteroposterior) at 100 strides are listed in **Table 2**. **Table S2** provides the CoV for all sample sizes.

**Figure 3.**
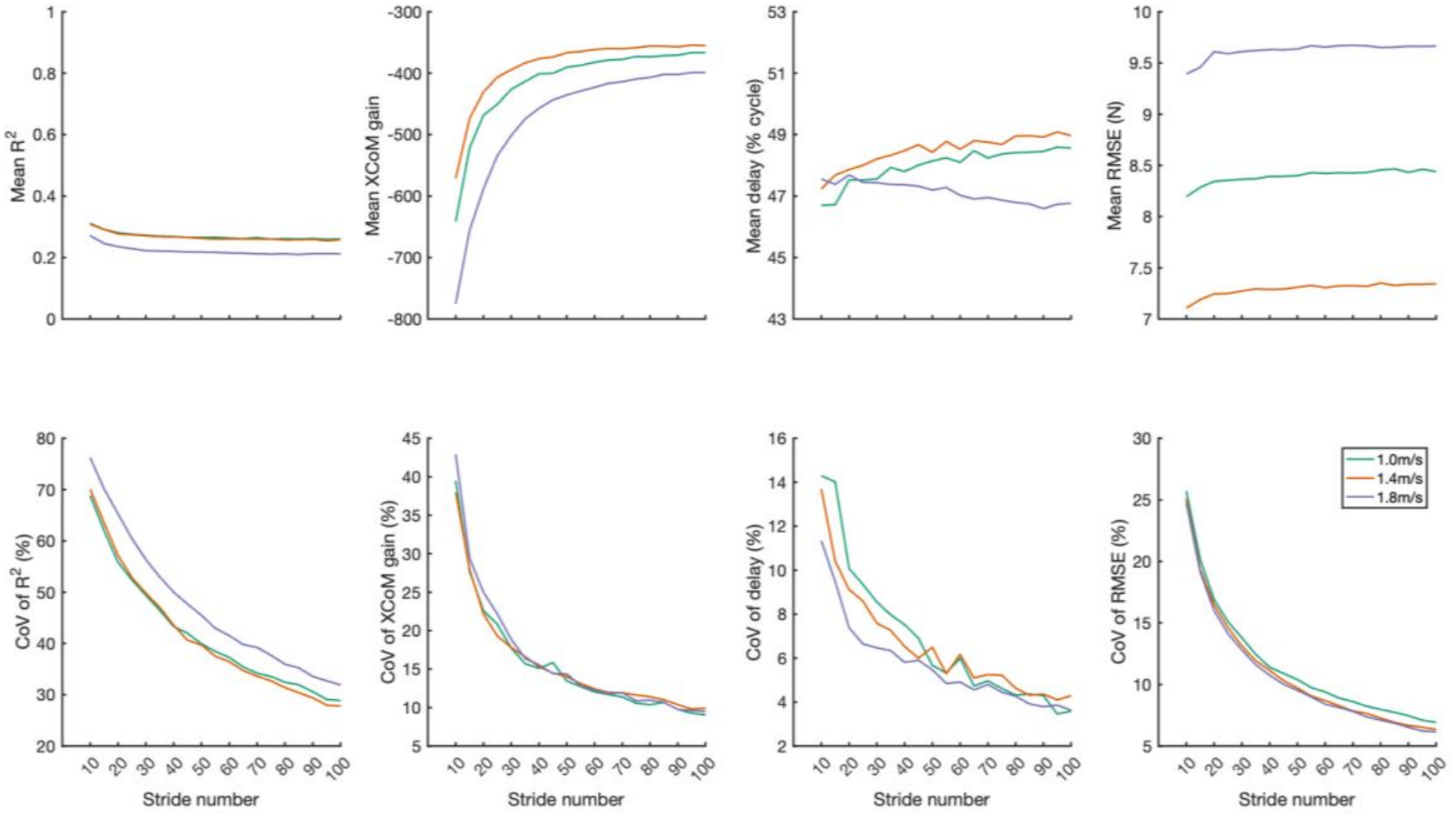
Statistical precision of the ground reaction force model metrics in the mediolateral direction, including *R*^2^, *XCoM* gain, delay and RMSE as a function of the number of strides analysed for the three walking speeds, expressed as mean model metrics and their corresponding coefficient of variation (CoV).

**Table 2.**
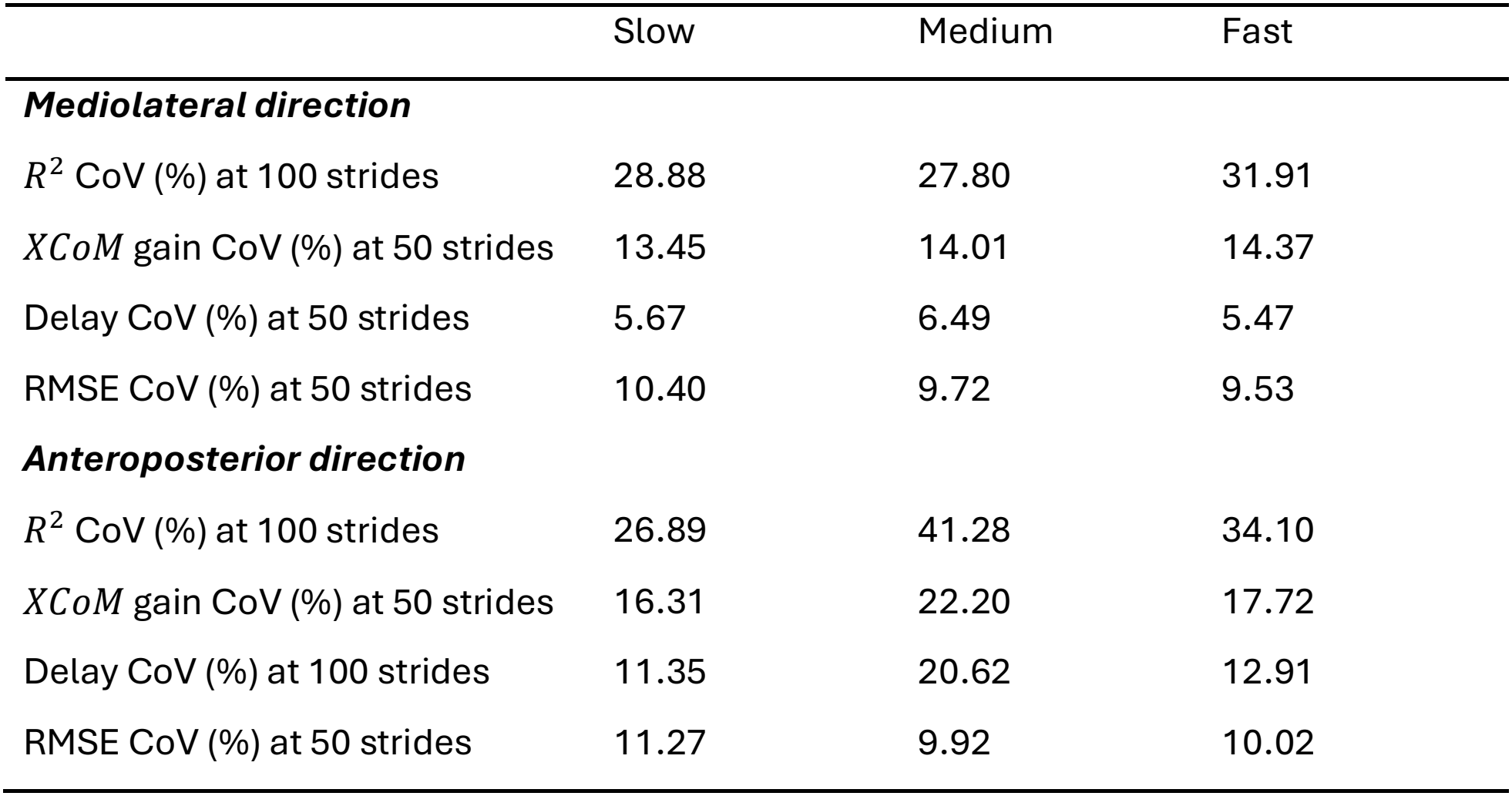
Coefficient of variation (CoV) for ground reaction force model metrics including *R*^2^, *XCoM* gain, delay and RMSE in both mediolateral and anteroposterior directions at strides where the decline begins to diminish.

|  | Slow | Medium | Fast |
|---|---|---|---|
| ***Mediolateral direction*** |  |  |  |
| *R*<sup>2</sup> CoV (%) at 100 strides | 28.88 | 27.80 | 31.91 |
| *XCoM* gain CoV (%) at 50 strides | 13.45 | 14.01 | 14.37 |
| Delay CoV (%) at 50 strides | 5.67 | 6.49 | 5.47 |
| RMSE CoV (%) at 50 strides | 10.40 | 9.72 | 9.53 |
| ***Anteroposterior direction*** |  |  |  |
| *R*<sup>2</sup> CoV (%) at 100 strides | 26.89 | 41.28 | 34.10 |
| *XCoM* gain CoV (%) at 50 strides | 16.31 | 22.20 | 17.72 |
| Delay CoV (%) at 100 strides | 11.35 | 20.62 | 12.91 |
| RMSE CoV (%) at 50 strides | 11.27 | 9.92 | 10.02 |

### Reliability of the ground reaction force model metrics

In both directions and at all walking speeds, the reliability of the model metrics increased as the number of strides increased. The absolute measurement error of the model metrics decreased as the number of strides increased (**Figures 4** and **S8)**.

In the mediolateral direction, the ICC of R² reached 0.5, interpreted as moderate reliability, for medium and fast walking speeds at 50 and 60 strides, respectively. It showed poor reliability even at 90 strides (*ICC*_90_ = 0.45) in slow walking. The *XCoM* gain showed moderate reliability from 35 strides onwards at slow walking speed and from 30 strides onwards at the medium walking speed; it reached good reliability from 50 strides onwards in fast walking. The delay still showed poor reliability in slow (*ICC*_90_ = 0.32) and medium (*ICC*_90_ = 0.09) walking speeds at 90 strides. It showed moderate reliability from 55 strides in fast walking. The RMSE showed good reliability at 15 strides at slow and medium speeds; it showed excellent reliability in fast walking from 35 strides onwards.

**Figure 4.**
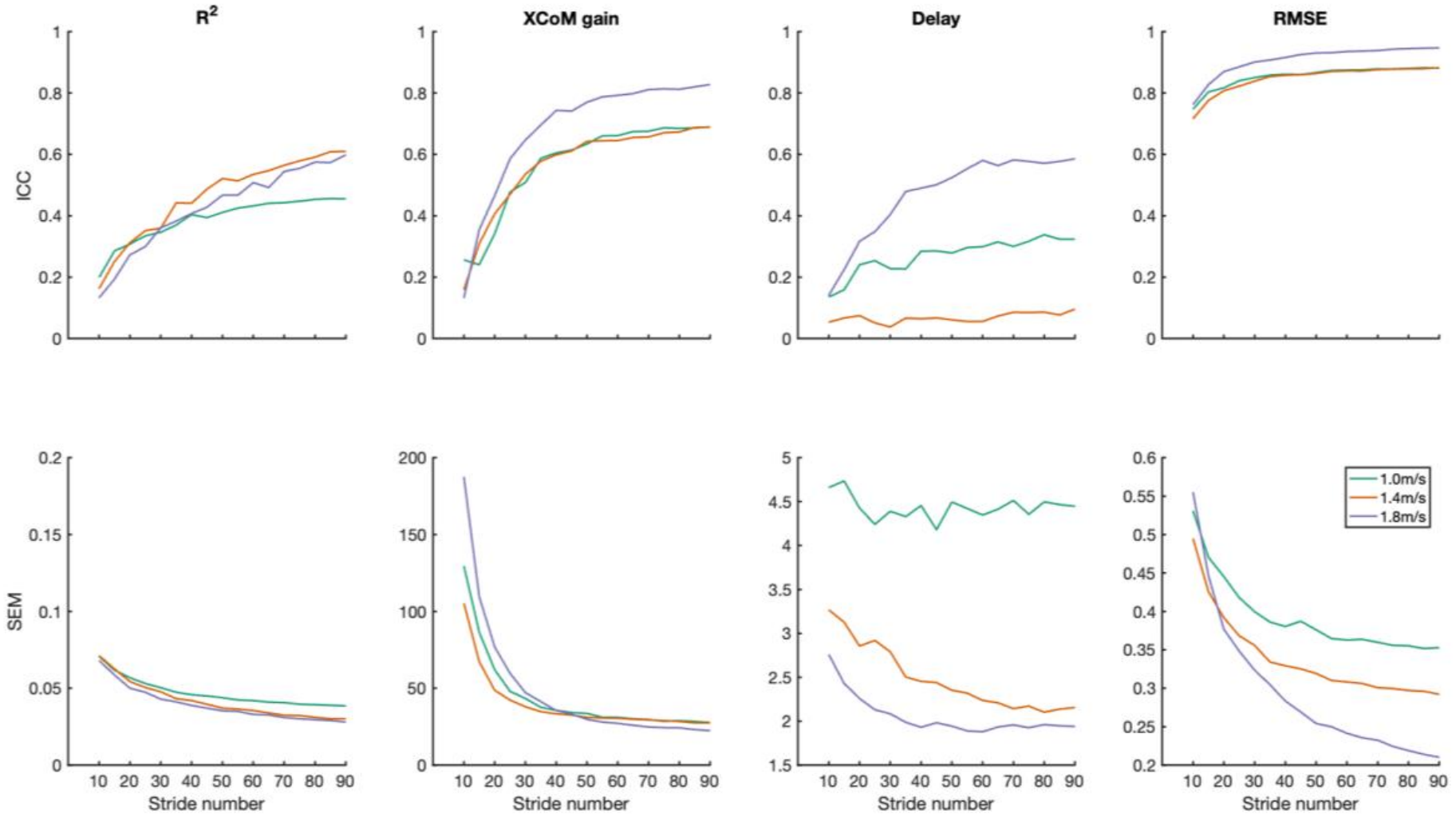
Reliability of the ground reaction force model metrics in the mediolateral direction including *R*^2^, *XCoM* gain, delay and RMSE as a function of number of strides analysed for three walking speeds, expressed as intraclass correlation coefficients (ICC) and standard measurement error (SEM).

In the anteroposterior direction, the R² showed poor reliability even at 90 strides for all walking speeds (slow walking: *ICC*_90_ = 0.17; medium walking: *ICC*_90_ = 0.11; fast walking: *ICC*_90_ = 0.44). Reliability of the *XCoM* gain remained poor at slow and medium walking speeds up to 90 strides (slow: *ICC*_90_ = 0.29; medium: *ICC*_90_ = 0.38), while it reached moderate reliability from 35 strides onwards in fast walking. The reliability of the delay remained poor for all walking speeds up to 90 strides (slow: *ICC*_90_ = 0.18; medium: *ICC*_90_ = 0.16; fast: *ICC*_90_ = 0.49). The RMSE showed good reliability at 50 strides at the slow walking speed, while it showed excellent reliability during medium and fast walking at 60 and 85 strides.

The SEM of all the metrics in both directions decreased as the number of strides increased (**Figures 4 and S8**). In the mediolateral direction, the decrease of the SEM became limited from 50 strides onwards for R², *XCoM* gain and delay. For the RMSE, the decrease of SEM became limited from 50 strides during slow and medium walking speeds, however, it presented a declining pattern up to 90 strides during fast walking. In the anteroposterior direction, the decrease of SEM in *R*^2^ and *XCoM* gain became limited from 50 strides. However, it still showed a decreasing trend up to 90 strides for delay and RMSE.

## Discussion

The current study provides insight into the statistical precision and reliability of stabilization metrics derived from the foot placement and ground reaction force models as a function of the number of strides. Overall bias of estimates was limited except at very low stride numbers. The precision and reliability increased as the number of strides increases. The ICC remained poor even at 90 strides for some metrics, the maximum number of strides used here. However, the SEM of metrics of both models reached relatively low levels indicating acceptable absolute errors between repeated measurements at all walking speeds.

The foot placement model yielded mean metrics and CoV, with poor to moderate test-retest reliability and relatively low absolute errors in both directions from 50 strides onwards. Previous literature has assessed the predictions of the foot placement model from several aspects. Stimpson et al. (2018) found that the *R*^2^ magnitude reached steady-state values within 25 strides for mediolateral foot placement at various walking speeds (0.2 - 1.2 m/s). Our results showed that *R*^2^ magnitudes gradually plateaued with increasing stride number, while the CoV reached a steady value at approximately 50 strides. Based on the results of our Monte Carlo simulation, we deem it reasonable to use at least 50 strides to ensure the stability of model outputs and their statistical precision. Biere et al. (2025) assessed the reliability of the foot placement at preferred walking speed in mediolateral direction. They found poor to moderate test-retest reliability of the *R*^2^, gains and RMSE of the foot placement model at 25 strides in healthy participants, which is in line with our results.

The ground reaction force model presented small changes in *R*^2^, *XCoM* gain, delay and RMSE values from 50 strides onwards, however, the change of CoV was different between metrics, directions and walking speeds. The relationship between the *XCoM* and the ground reaction force is stronger during certain phases of the gait cycle. Therefore, we also presented the *R*^2^ and *XCoM* gain at the moments that they reached their peak values (**Figures S6 and S7)**. The mean *R*^2^ ranged from 0.2 to 0.4 and the peak *R*^2^ ranged from 0.4 to 0.7 indicating the model explain only a limited portion of the variance in ground reaction force. The peak *R*^2^ showed lower CoV overall compared with the mean *R*^2^ indicating less relative variability. While the mean *XCoM* gain showed substantial changes with increasing stride number, reaching a plateau at 40 strides in the mediolateral direction and 60 strides in the anteroposterior direction. The model exhibited greater bias in the mean *XCoM* gain when fewer strides were included. The mean delay fluctuated within a small range across stride numbers in both directions indicating a relatively robust estimation. However, the CoV of the delay in the anteroposterior direction continued to decrease even at 100 strides, indicating that the precision of the estimate had not yet plateaued. Therefore, more strides may be required to obtain a more consistent estimate of the delay in the anteroposterior prediction. Regarding reliability, all metrics except the RMSE demonstrated poor to moderate reliability, whereas RMSE showed good to excellent reliability. All metrics showed relatively small SEM values. Overall, based on the results above, the ground reaction force model allows characterization of feedback control of the *XCoM* through modulation of horizontal ground reaction force with a feasible number of strides to measure.

Although the ICC results indicated poor to moderate reliability for most metrics of both models, the relatively low SEM values indicate that the absolute measurement errors were small. ICC values are highly dependent on the heterogeneity of the study sample, as they reflect the proportion of total variance attributable to between-subject differences (de Vet et al., 2006). Consequently, the ICC results may be affected by the relatively homogeneous walking characteristics of the participants. Besides, ICC results may be low when interpreted in the context of application of the models at the individual level, while lower ICC values may be acceptable when metrics are used at the group level in scientific studies, where random measurement errors are attenuated by averaging across participants. Therefore, interpretation of the reliability results should consider the intended level of application.

The current study has several limitations. First, our analysis was based on the data from healthy younger adults only. This may limit the generalizability of our findings to other populations such as people with disorders. Second, regarding test-retest reliability, in our study, all measurements for each participant were conducted within one day. Potentially behavioral variability and effects measurement errors are larger between sessions. Also, fatigue and learning effects may have influenced the results. Third, we may have overestimated the CoV in the current study. In the analysis of statistical precision, we selected strides randomly from three repeated walking trials. The standard deviation includes not only within-trial variability but also between-trial variability.

## Conclusion

This study used Monte Carlo simulation to provide practical guidelines for experimental design when applying the foot placement and ground reaction force models. The stabilization metrics can be measured using a relatively low number of strides, although the statistical precision and reliability vary across metrics. Therefore, the number of strides required should be considered in relation to the specific model outcome and its intended application.

