## Supplementary Materials for "How stride number affects statistical precision and within session test–retest reliability of metrics characterizing the stabilization of walking"

### Foot placement model

#### Gait variability

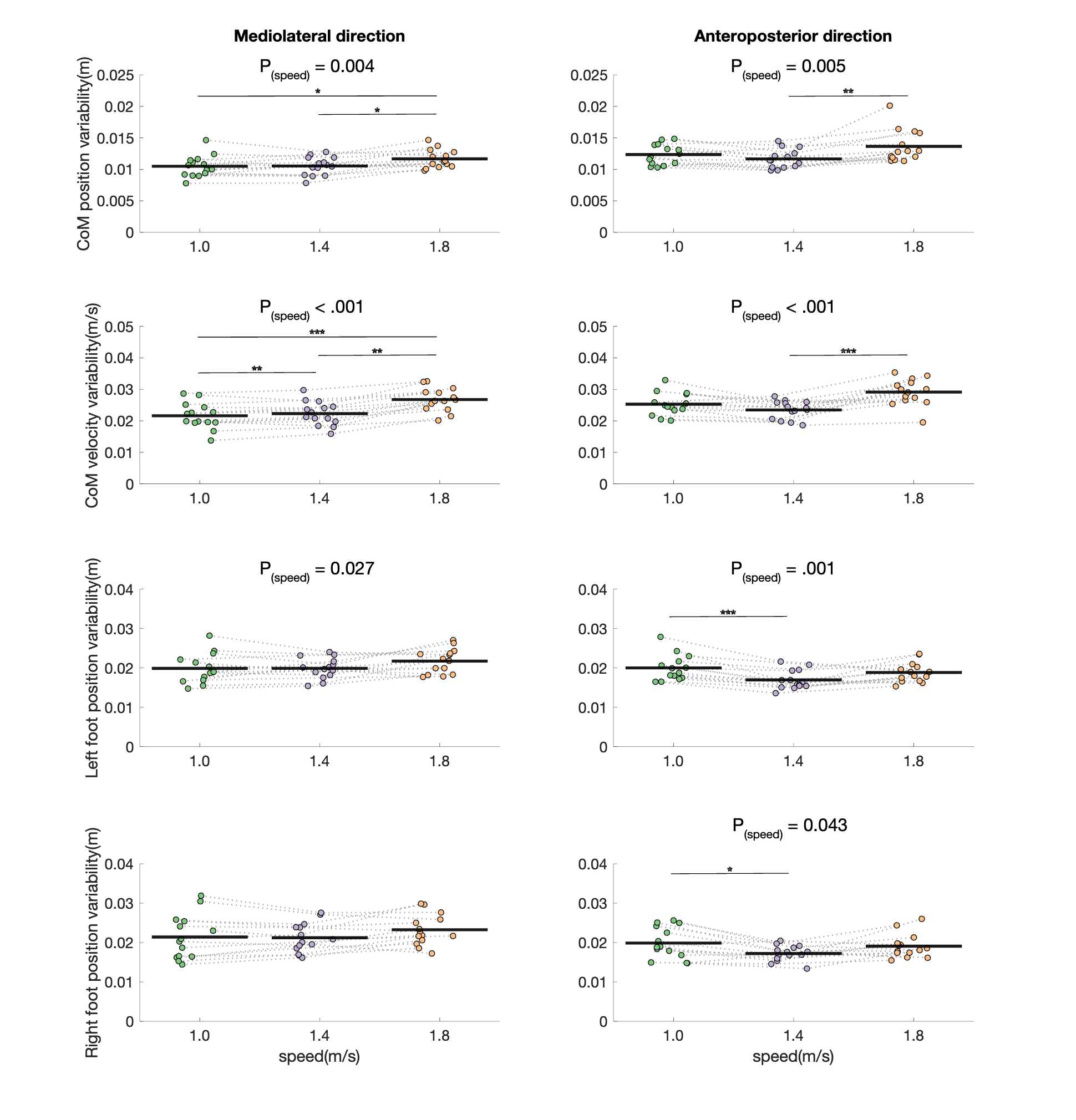

Figure S1 The variability of gait characteristics (CoM variability and CoM velocity variability during the swing phase, and foot position variability of both feet during the subsequent mid-stance) that are relevant for the foot placement model in both mediolateral and anteroposterior directions in three walking speeds.

#### Statistical precision

##### Averaged metrics values across half gait cycle in the anteroposterior direction

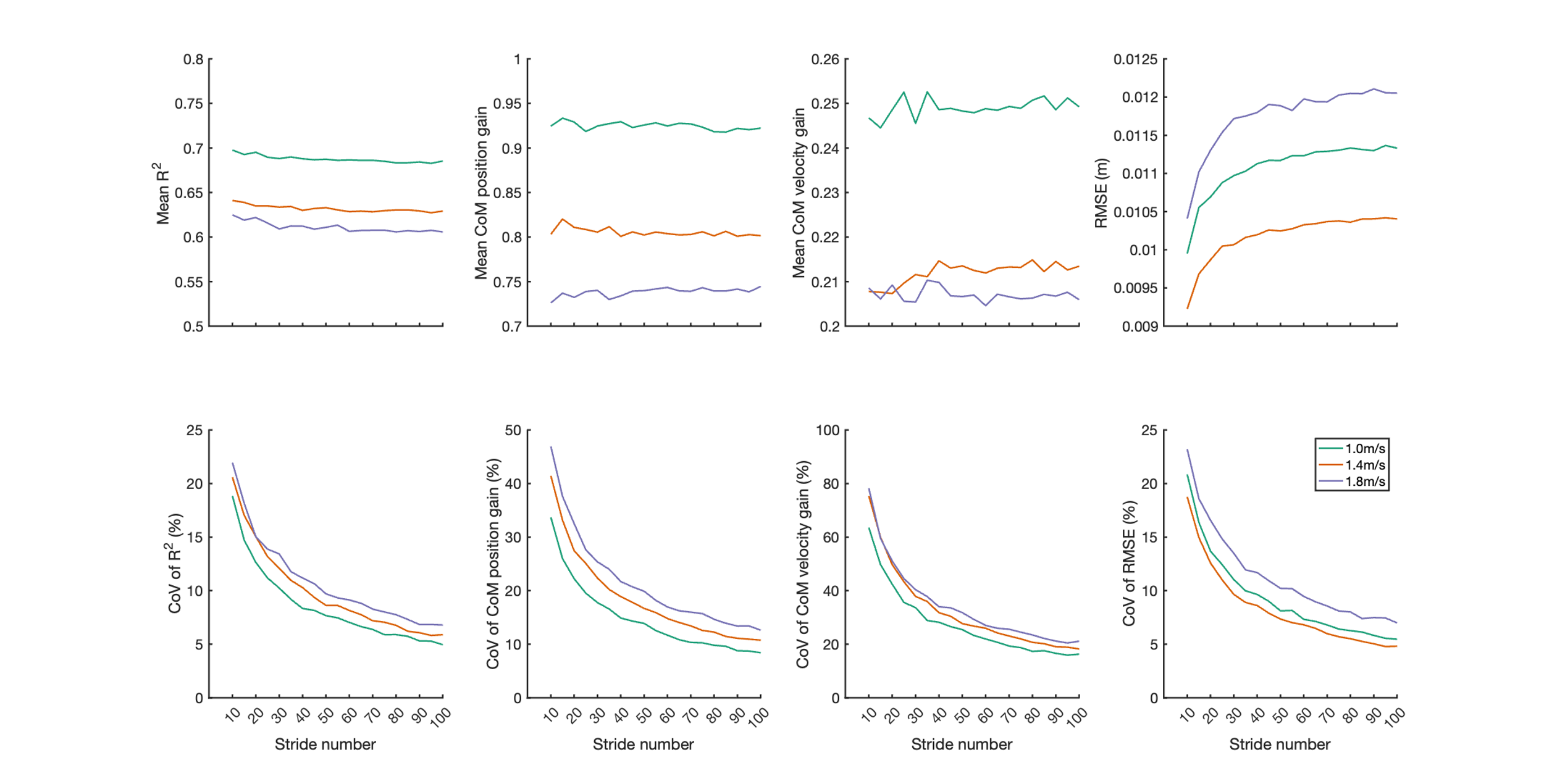

Figure S2 Statistical precision of the foot placement model metrics in the anteroposterior direction, including $R^{2}$, CoM position gain, CoM velocity gain and RMSE as a function of the number of strides analyzed for the three walking speeds, expressed as mean model metrics and their corresponding coefficient of variation (CoV).

##### Coefficient of variation

Table S1 Coefficient of variation (CoV) for foot placement model metrics including R2, CoM position gain, CoM velocity gain and RMSE at stride number from 10 to 100 in mediolateral directions in slow, medium and fast walking speed.

| Stride number | R2 | CoM position gain | CoM velocity gain | RMSE |
| --- | --- | --- | --- | --- |
| ***Slow walking speed (1.0 m/s)*** | | | | |
| 10 | 6.40 | 21.14 | 67.19 | 19.44 |
| 15 | 4.87 | 16.73 | 52.10 | 14.91 |
| 20 | 3.89 | 13.71 | 41.86 | 12.40 |
| 25 | 3.70 | 11.58 | 36.37 | 11.30 |
| 30 | 3.32 | 10.98 | 34.42 | 10.09 |
| 35 | 3.04 | 10.19 | 31.55 | 8.97 |
| 40 | 2.75 | 9.29 | 29.58 | 8.39 |
| 45 | 2.61 | 8.57 | 28.21 | 7.72 |
| 50 | 2.48 | 8.26 | 24.80 | 7.56 |
| 55 | 2.22 | 7.70 | 24.40 | 6.85 |
| 60 | 2.23 | 7.22 | 22.72 | 6.90 |
| 65 | 2.15 | 6.75 | 21.66 | 6.50 |
| 70 | 1.92 | 6.37 | 19.98 | 6.10 |
| 75 | 1.86 | 6.40 | 19.75 | 5.95 |
| 80 | 1.75 | 5.99 | 19.02 | 5.60 |
| 85 | 1.70 | 5.73 | 18.00 | 5.19 |
| 90 | 1.69 | 5.47 | 17.29 | 5.17 |
| 95 | 1.64 | 5.26 | 17.18 | 5.16 |
| 100 | 1.54 | 5.24 | 16.72 | 4.73 |
| ***Medium walking speed (1.4 m/s)*** | | | | |
| 10 | 5.04 | 19.58 | 57.75 | 18.88 |
| 15 | 3.74 | 15.31 | 45.85 | 15.04 |
| 20 | 3.27 | 12.55 | 36.50 | 12.51 |
| 25 | 2.86 | 11.14 | 32.85 | 10.92 |
| 30 | 2.61 | 10.00 | 29.41 | 10.54 |
| 35 | 2.31 | 9.02 | 25.75 | 9.13 |
| 40 | 2.25 | 8.19 | 24.20 | 8.36 |
| 45 | 2.04 | 7.71 | 23.00 | 8.15 |
| 50 | 1.89 | 7.24 | 21.45 | 7.26 |
| 55 | 1.81 | 6.72 | 20.09 | 6.94 |
| 60 | 1.65 | 6.54 | 19.56 | 6.44 |
| 65 | 1.67 | 6.29 | 18.54 | 6.18 |
| 70 | 1.55 | 6.03 | 17.26 | 5.94 |
| 75 | 1.52 | 5.81 | 17.00 | 5.74 |
| 80 | 1.42 | 5.43 | 16.27 | 5.41 |
| 85 | 1.32 | 4.96 | 15.19 | 5.32 |
| 90 | 1.27 | 5.02 | 14.51 | 4.96 |
| 95 | 1.28 | 4.80 | 14.13 | 4.88 |
| 100 | 1.16 | 4.75 | 14.02 | 4.79 |
| ***Fast walking speed (1.8 m/s)*** | | | | |
| 10 | 4.46 | 20.68 | 56.72 | 18.99 |
| 15 | 3.37 | 16.61 | 47.32 | 14.87 |
| 20 | 2.83 | 13.59 | 40.19 | 12.40 |
| 25 | 2.46 | 12.07 | 33.65 | 10.66 |
| 30 | 2.32 | 10.45 | 30.26 | 9.68 |
| 35 | 1.98 | 9.69 | 28.75 | 8.82 |
| 40 | 1.89 | 9.40 | 26.55 | 8.34 |
| 45 | 1.70 | 8.53 | 24.56 | 7.57 |
| 50 | 1.66 | 8.31 | 24.44 | 7.06 |
| 55 | 1.57 | 7.67 | 22.31 | 6.84 |
| 60 | 1.46 | 7.52 | 21.22 | 6.48 |
| 65 | 1.35 | 6.94 | 19.58 | 5.99 |
| 70 | 1.35 | 6.37 | 18.24 | 5.72 |
| 75 | 1.30 | 6.29 | 18.25 | 5.35 |
| 80 | 1.18 | 6.12 | 17.95 | 5.32 |
| 85 | 1.19 | 5.94 | 16.75 | 5.26 |
| 90 | 1.11 | 5.59 | 16.21 | 4.95 |
| 95 | 1.11 | 5.29 | 15.31 | 4.90 |
| 100 | 1.04 | 5.38 | 15.45 | 4.63 |

Table S2 Coefficient of variation (CoV) for foot placement model metrics including R2, CoM position gain, CoM velocity gain and RMSE at stride number from 10 to 100 in anteroposterior directions in slow, medium and fast walking speed.

| Stride number | R2 | CoM position gain | CoM velocity gain | RMSE |
| --- | --- | --- | --- | --- |
| ***Slow walking speed (1.0 m/s)*** | | | | |
| 10 | 18.84 | 33.69 | 63.55 | 20.86 |
| 15 | 14.74 | 25.99 | 49.76 | 16.38 |
| 20 | 12.64 | 22.22 | 42.44 | 13.68 |
| 25 | 11.19 | 19.53 | 35.62 | 12.43 |
| 30 | 10.25 | 17.77 | 33.66 | 11.03 |
| 35 | 9.20 | 16.58 | 28.84 | 9.99 |
| 40 | 8.34 | 14.88 | 28.21 | 9.65 |
| 45 | 8.16 | 14.32 | 26.58 | 9.01 |
| 50 | 7.67 | 13.89 | 25.47 | 8.12 |
| 55 | 7.46 | 12.55 | 23.27 | 8.15 |
| 60 | 7.04 | 11.69 | 21.95 | 7.32 |
| 65 | 6.65 | 10.84 | 20.73 | 7.13 |
| 70 | 6.38 | 10.34 | 19.32 | 6.80 |
| 75 | 5.89 | 10.26 | 18.73 | 6.42 |
| 80 | 5.90 | 9.81 | 17.34 | 6.26 |
| 85 | 5.74 | 9.62 | 17.58 | 6.14 |
| 90 | 5.31 | 8.79 | 16.61 | 5.82 |
| 95 | 5.29 | 8.72 | 15.93 | 5.55 |
| 100 | 4.95 | 8.41 | 16.29 | 5.47 |
| ***Medium walking speed (1.4 m/s)*** | | | | |
| 10 | 20.59 | 41.45 | 75.36 | 18.76 |
| 15 | 17.04 | 33.18 | 60.01 | 14.97 |
| 20 | 15.05 | 27.44 | 49.74 | 12.58 |
| 25 | 13.18 | 25.08 | 43.34 | 11.00 |
| 30 | 12.08 | 22.36 | 37.88 | 9.65 |
| 35 | 10.97 | 20.22 | 35.94 | 8.90 |
| 40 | 10.28 | 18.89 | 31.77 | 8.61 |
| 45 | 9.37 | 17.81 | 30.45 | 7.90 |
| 50 | 8.62 | 16.68 | 27.70 | 7.35 |
| 55 | 8.62 | 15.91 | 26.75 | 7.01 |
| 60 | 8.15 | 14.79 | 25.99 | 6.81 |
| 65 | 7.76 | 14.07 | 24.21 | 6.48 |
| 70 | 7.19 | 13.42 | 23.08 | 5.99 |
| 75 | 7.05 | 12.58 | 21.99 | 5.70 |
| 80 | 6.76 | 12.26 | 20.70 | 5.51 |
| 85 | 6.21 | 11.46 | 20.19 | 5.26 |
| 90 | 6.07 | 11.11 | 19.06 | 5.04 |
| 95 | 5.82 | 10.94 | 18.89 | 4.78 |
| 100 | 5.89 | 10.76 | 18.23 | 4.82 |
| ***Fast walking speed (1.8 m/s)*** | | | | |
| 10 | 21.95 | 46.95 | 78.25 | 23.22 |
| 15 | 18.17 | 37.61 | 59.56 | 18.59 |
| 20 | 15.04 | 32.51 | 51.08 | 16.57 |
| 25 | 13.88 | 27.62 | 44.50 | 14.83 |
| 30 | 13.43 | 25.38 | 40.37 | 13.48 |
| 35 | 11.78 | 24.00 | 37.80 | 11.94 |
| 40 | 11.18 | 21.71 | 33.99 | 11.69 |
| 45 | 10.65 | 20.71 | 33.60 | 10.93 |
| 50 | 9.71 | 19.89 | 31.79 | 10.22 |
| 55 | 9.33 | 18.19 | 29.24 | 10.19 |
| 60 | 9.13 | 16.96 | 27.01 | 9.46 |
| 65 | 8.82 | 16.25 | 25.97 | 8.96 |
| 70 | 8.27 | 15.99 | 25.61 | 8.57 |
| 75 | 8.01 | 15.71 | 24.50 | 8.10 |
| 80 | 7.76 | 14.66 | 23.47 | 8.01 |
| 85 | 7.31 | 13.92 | 22.16 | 7.39 |
| 90 | 6.84 | 13.39 | 21.18 | 7.49 |
| 95 | 6.84 | 13.41 | 20.47 | 7.45 |
| 100 | 6.79 | 12.62 | 21.12 | 6.99 |

#### Within session test-retest reliablity

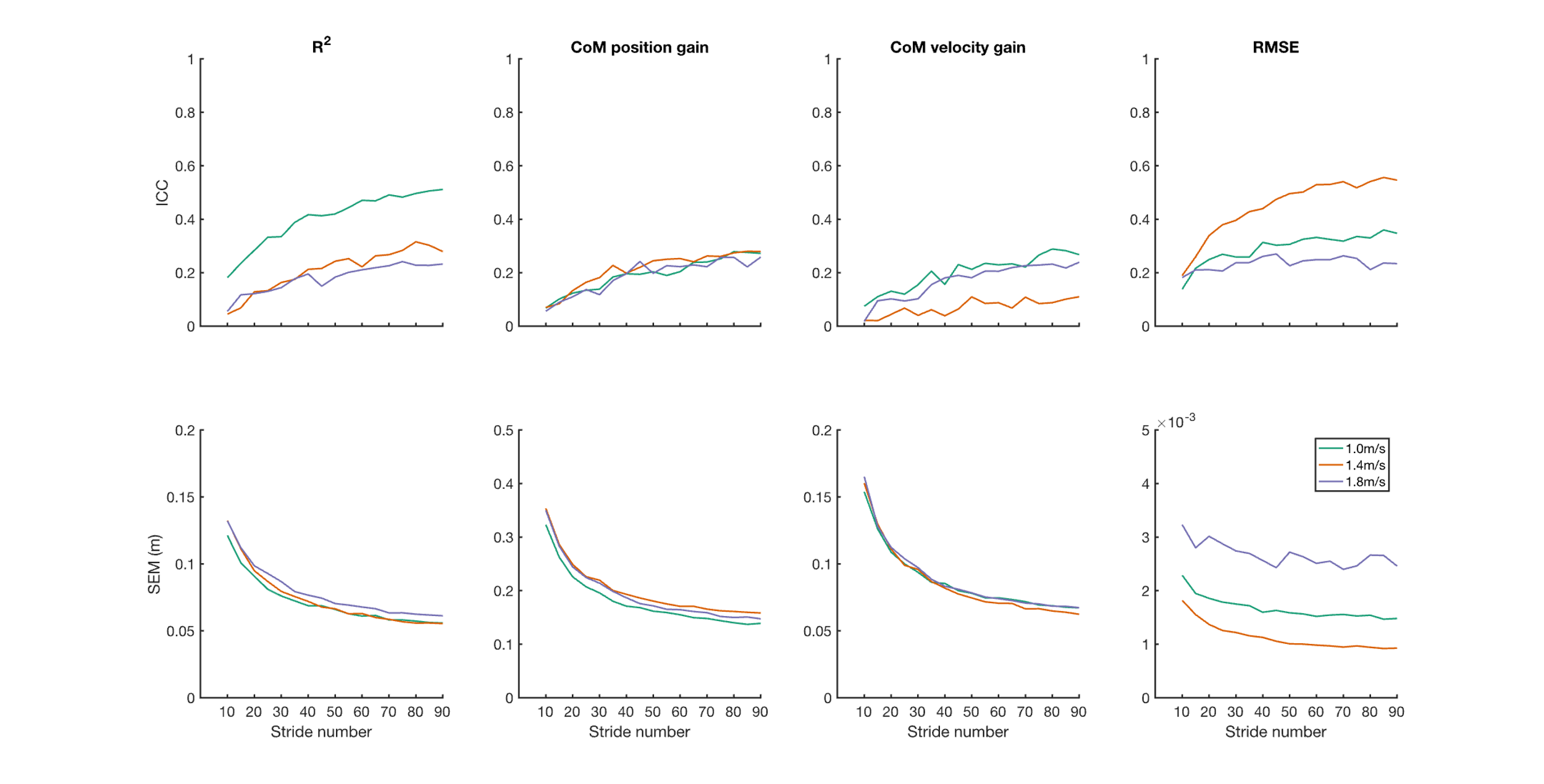

Figure S3 Reliability of the foot placement model metrics in the anteroposterior direction, including $R^{2}$, CoM position gain, CoM velocity gain and RMSE as a function of number of strides analyzed for the three walking speeds, expressed as intraclass correlation coefficients (ICC) and standard errors of measurement (SEM).

### Ground reaction force model

#### Gait variability

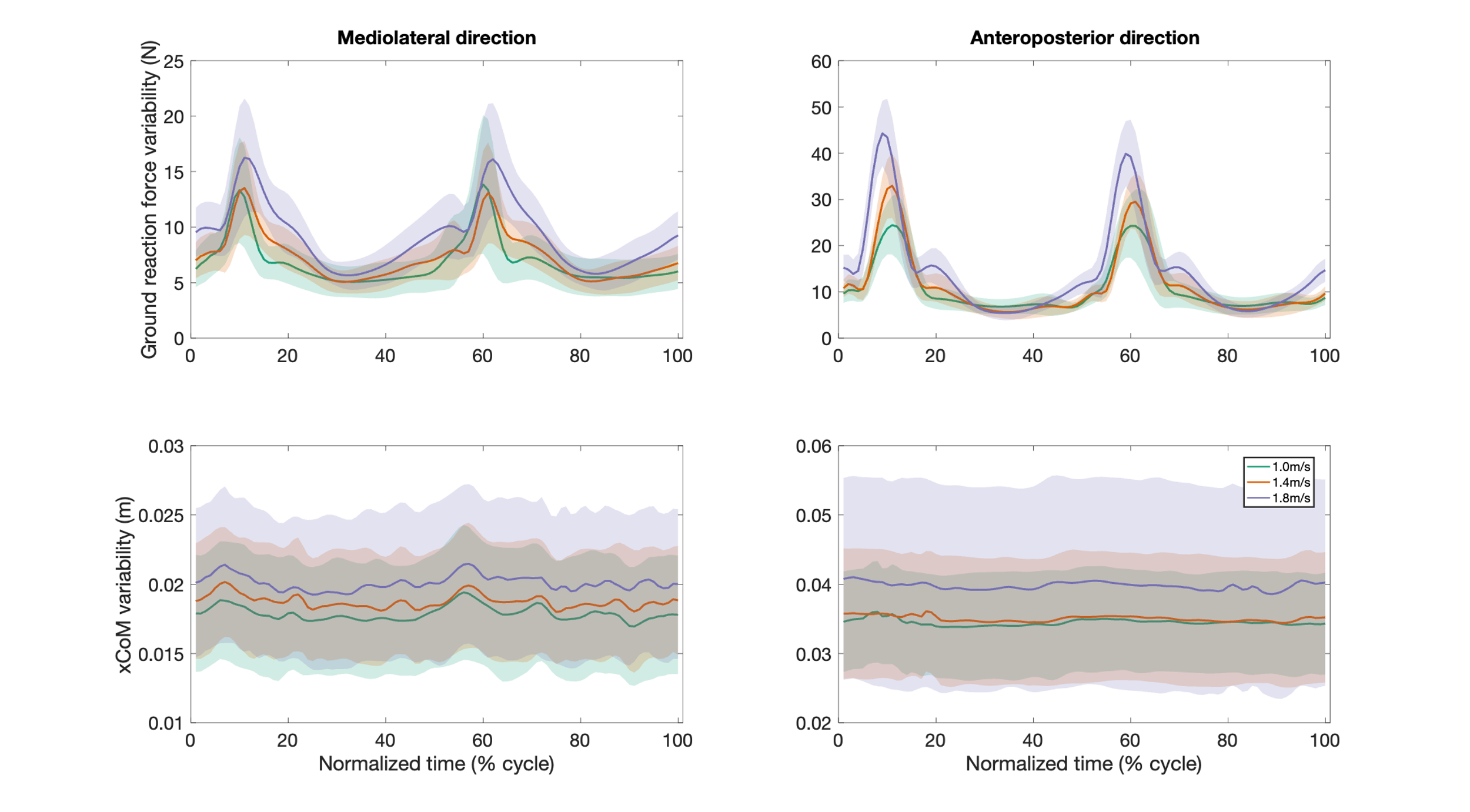

Figure S4 The variability of gait characteristics (ground reaction force and xCoM during the whole gait cycle) that are relevant for the ground reaction force model in both mediolateral and anteroposterior directions in three walking speeds. The variables were expressed as deviations from their averaged values.

#### Statistical precision

##### Averaged metrics values across half gait cycle in the anteroposterior direction

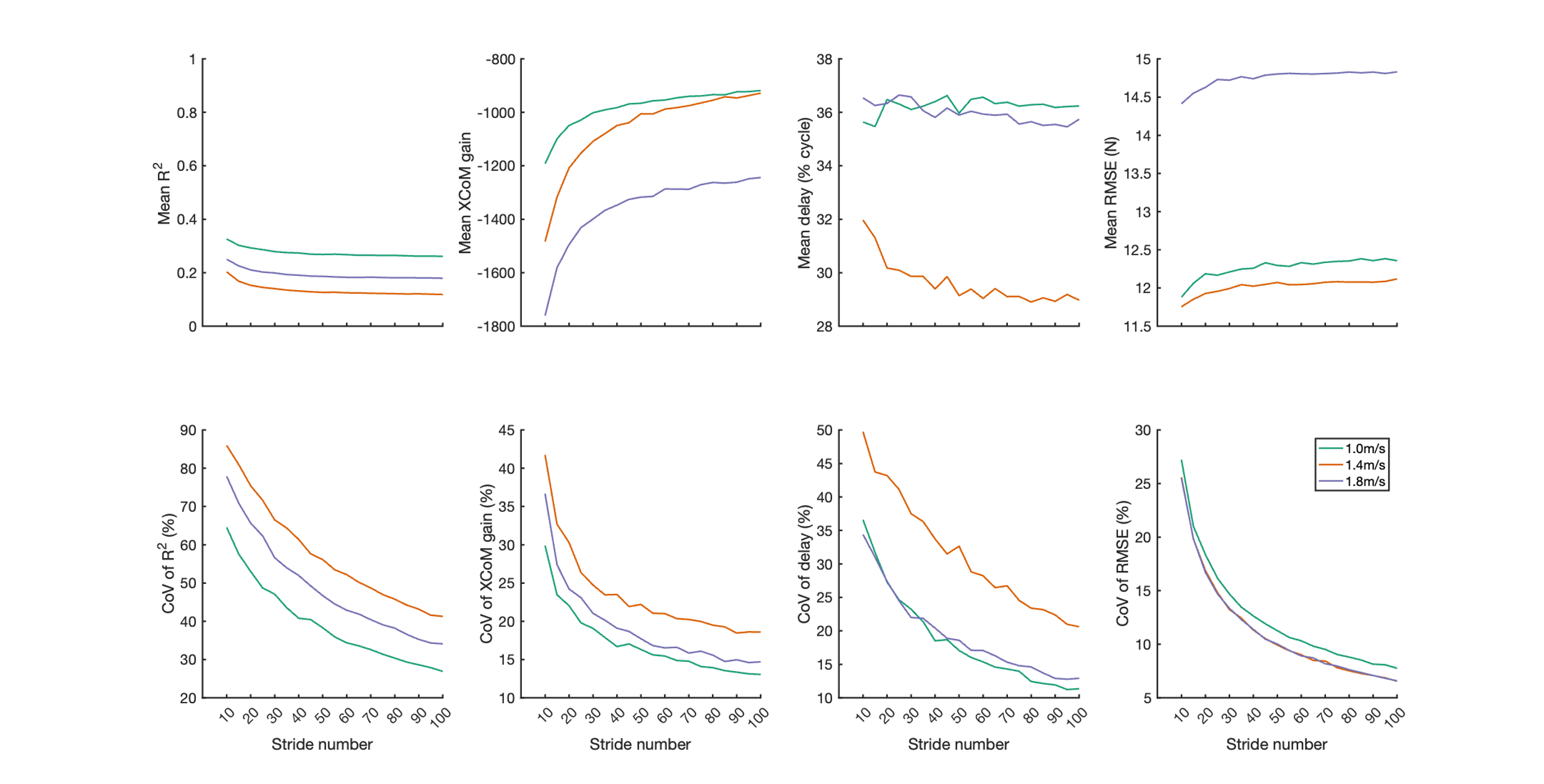

Figure S5 Statistical precision of the ground reaction force model metrics in the anteroposterior direction, including $R^{2}$, $XCoM$ gain, delay and RMSE as a function of the number of strides analyzed for the three walking speeds, expressed as mean model metrics and their corresponding coefficient of variation (CoV).

##### Peak metrics values extracted from half gait cycle in the mediolateral direction

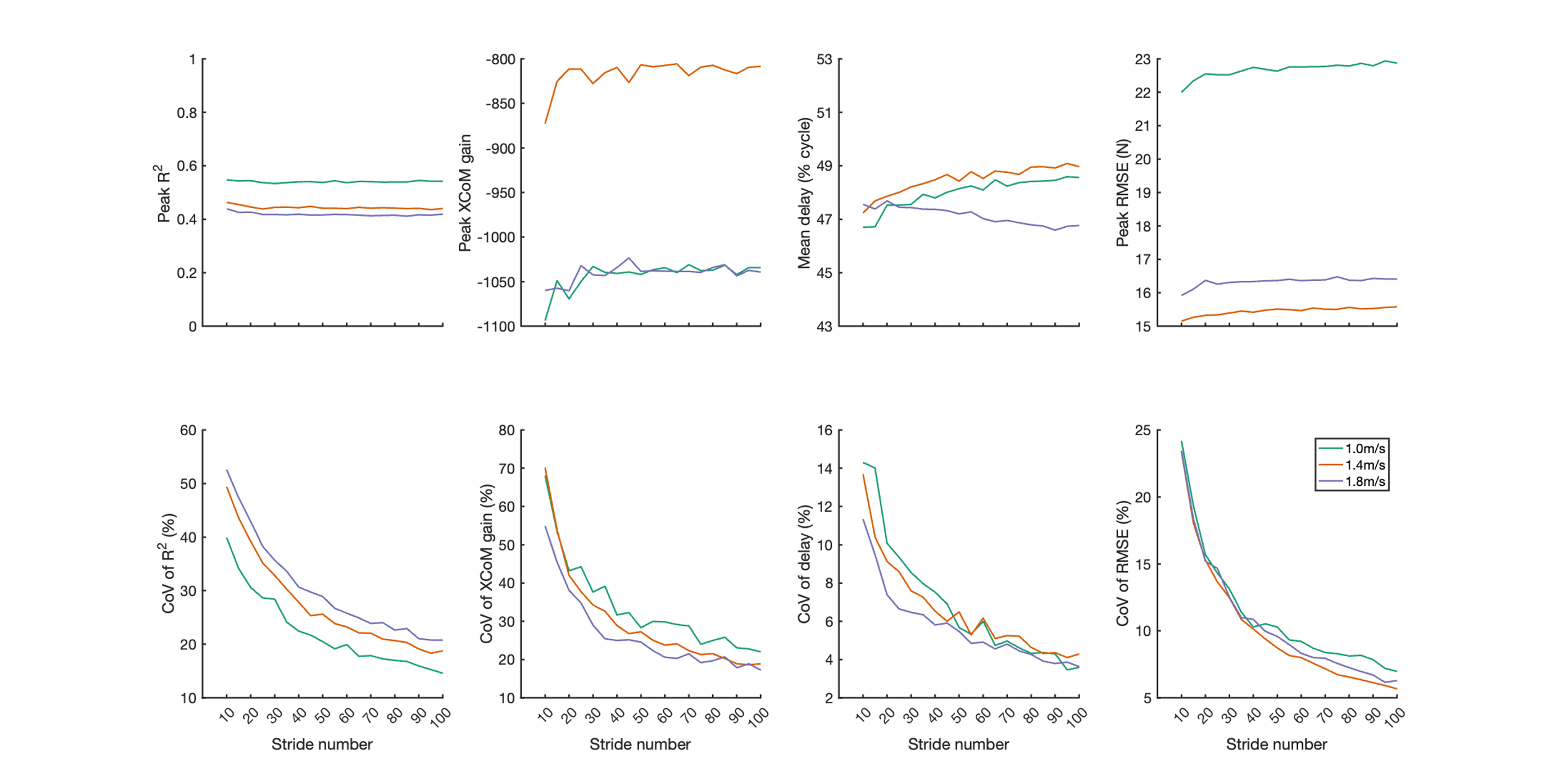

Figure S6 Statistical precsion of R2, xCoM gain, delay, and RMSE from the ground reaction force model and their corresponding coefficient of variance (CoV) as a function of stride number during three walking speeds in the mediolateral direction. R2, xCoM gain and RMSE were represented as their peak values.

##### Peak metrics values extracted from half gait cycle in the anteroposterior direction

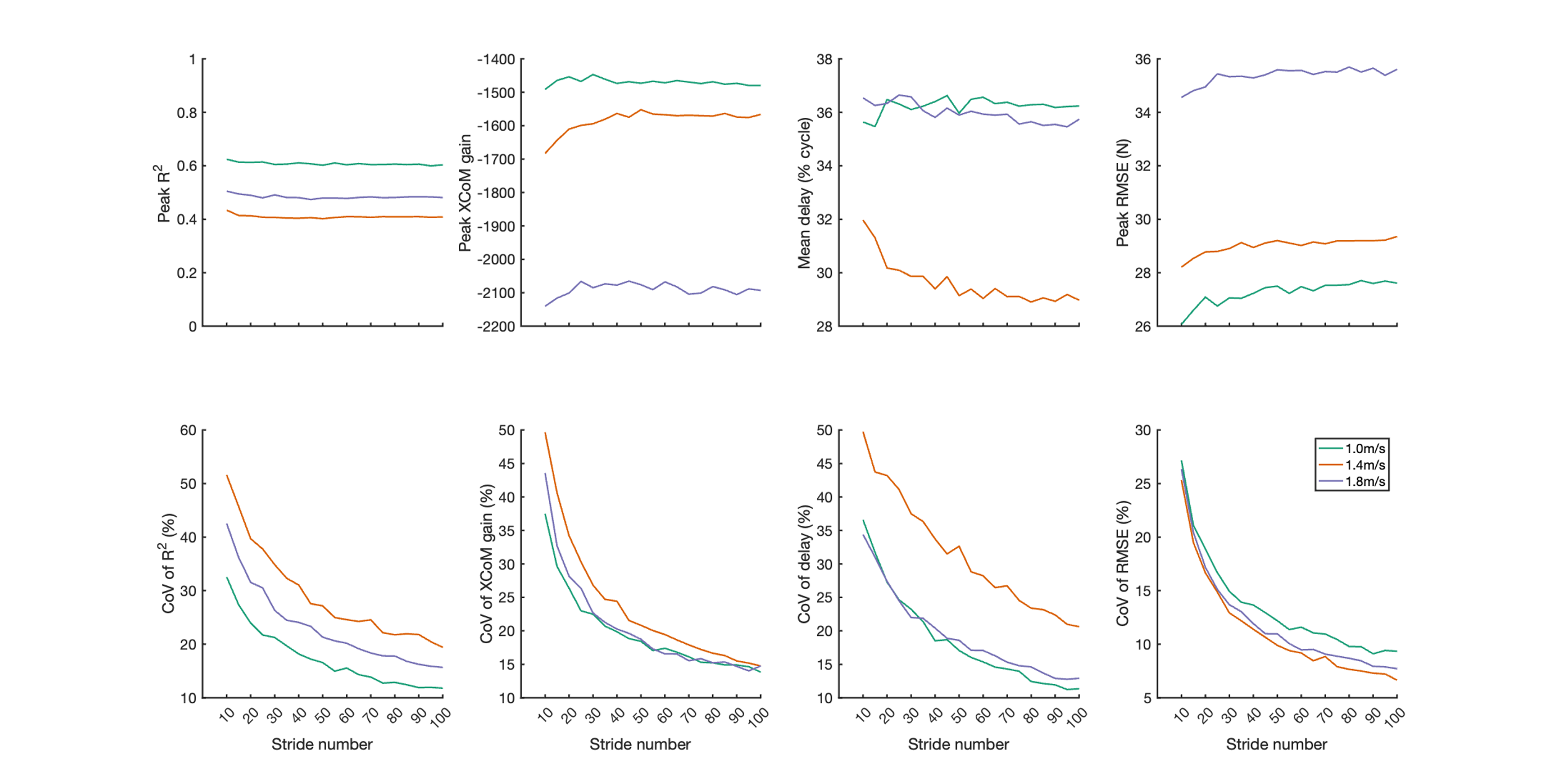

Figure S7 Statistical precsion of R2, xCoM gain, delay, and RMSE from the ground reaction force model and their corresponding coefficient of variance (CoV) as a function of stride number during three walking speeds in the anteroposterior direction. R2, xCoM gain and RMSE were represented as their peak values.

##### Coefficient of variation

Table S3 Coefficient of variation (CoV) for ground reaction force model metrics including R2, xCoM gain, delay and RMSE at stride number from 10 to 100 in the mediolateral directions in slow, medium and fast walking speed.

| Stride number | R2 | xCoM gain | delay | RMSE |
| --- | --- | --- | --- | --- |
| ***Slow walking speed (1.0 m/s)*** | | | | |
| 10 | 68.86 | 39.48 | 14.30 | 25.72 |
| 15 | 61.99 | 27.69 | 14.02 | 20.15 |
| 20 | 55.84 | 22.58 | 10.08 | 16.91 |
| 25 | 52.38 | 20.81 | 9.35 | 15.10 |
| 30 | 49.38 | 17.74 | 8.55 | 13.80 |
| 35 | 46.46 | 15.70 | 7.97 | 12.45 |
| 40 | 43.30 | 15.09 | 7.52 | 11.41 |
| 45 | 41.98 | 15.86 | 6.91 | 10.90 |
| 50 | 39.92 | 13.45 | 5.67 | 10.40 |
| 55 | 38.43 | 12.73 | 5.33 | 9.75 |
| 60 | 37.26 | 12.04 | 5.99 | 9.39 |
| 65 | 35.42 | 11.70 | 4.74 | 8.90 |
| 70 | 34.20 | 11.38 | 4.96 | 8.61 |
| 75 | 33.55 | 10.58 | 4.62 | 8.23 |
| 80 | 32.43 | 10.37 | 4.32 | 7.97 |
| 85 | 31.96 | 10.68 | 4.36 | 7.74 |
| 90 | 30.60 | 9.77 | 4.29 | 7.46 |
| 95 | 29.08 | 9.28 | 3.46 | 7.10 |
| 100 | 28.88 | 9.05 | 3.59 | 6.93 |
| ***Medium walking speed (1.4 m/s)*** | | | | |
| 10 | 70.09 | 37.97 | 13.69 | 25.09 |
| 15 | 63.50 | 27.97 | 10.41 | 19.38 |
| 20 | 57.18 | 22.14 | 9.13 | 16.48 |
| 25 | 52.85 | 19.30 | 8.59 | 14.61 |
| 30 | 49.82 | 17.81 | 7.59 | 13.14 |
| 35 | 47.04 | 16.62 | 7.26 | 11.93 |
| 40 | 43.57 | 15.29 | 6.53 | 11.15 |
| 45 | 40.64 | 14.50 | 6.00 | 10.30 |
| 50 | 39.72 | 14.01 | 6.49 | 9.72 |
| 55 | 37.50 | 13.12 | 5.28 | 9.06 |
| 60 | 36.45 | 12.44 | 6.16 | 8.69 |
| 65 | 34.72 | 11.96 | 5.10 | 8.27 |
| 70 | 33.61 | 11.93 | 5.25 | 7.84 |
| 75 | 32.70 | 11.63 | 5.22 | 7.64 |
| 80 | 31.43 | 11.41 | 4.63 | 7.27 |
| 85 | 30.39 | 11.01 | 4.32 | 6.92 |
| 90 | 29.39 | 10.37 | 4.36 | 6.68 |
| 95 | 27.96 | 9.82 | 4.10 | 6.52 |
| 100 | 27.81 | 9.90 | 4.29 | 6.34 |
| ***Fast walking speed (1.8 m/s)*** | | | | |
| 10 | 76.23 | 42.92 | 11.34 | 24.76 |
| 15 | 70.13 | 29.41 | 9.49 | 19.15 |
| 20 | 65.29 | 24.98 | 7.38 | 16.01 |
| 25 | 60.45 | 22.16 | 6.65 | 14.13 |
| 30 | 56.37 | 18.88 | 6.47 | 12.81 |
| 35 | 52.98 | 16.38 | 6.34 | 11.61 |
| 40 | 50.00 | 15.55 | 5.81 | 10.75 |
| 45 | 47.67 | 14.43 | 5.90 | 10.02 |
| 50 | 45.48 | 14.37 | 5.47 | 9.53 |
| 55 | 42.95 | 12.83 | 4.85 | 9.00 |
| 60 | 41.53 | 12.29 | 4.91 | 8.40 |
| 65 | 39.80 | 11.82 | 4.55 | 8.13 |
| 70 | 39.22 | 11.92 | 4.81 | 7.82 |
| 75 | 37.70 | 10.89 | 4.45 | 7.37 |
| 80 | 35.95 | 10.96 | 4.27 | 7.10 |
| 85 | 35.24 | 10.69 | 3.92 | 6.86 |
| 90 | 33.56 | 9.77 | 3.79 | 6.53 |
| 95 | 32.71 | 9.60 | 3.86 | 6.23 |
| 100 | 31.91 | 9.49 | 3.63 | 6.16 |

Table S4 Coefficient of variation (CoV) for ground reaction force model metrics including R2, xCoM gain, delay and RMSE at stride number from 10 to 100 in the anteroposterior directions in slow, medium and fast walking speed.

| Stride number | R2 | xCoM gain | delay | RMSE |
| --- | --- | --- | --- | --- |
| ***Slow walking speed (1.0 m/s)*** | | | | |
| 10 | 64.55 | 29.90 | 36.58 | 27.22 |
| 15 | 57.61 | 23.45 | 31.73 | 21.01 |
| 20 | 53.02 | 22.04 | 27.28 | 18.38 |
| 25 | 48.69 | 19.79 | 24.63 | 16.18 |
| 30 | 47.08 | 19.08 | 23.24 | 14.70 |
| 35 | 43.54 | 17.87 | 21.38 | 13.46 |
| 40 | 40.78 | 16.69 | 18.51 | 12.64 |
| 45 | 40.44 | 17.03 | 18.68 | 11.91 |
| 50 | 38.29 | 16.31 | 17.06 | 11.27 |
| 55 | 35.92 | 15.61 | 16.03 | 10.63 |
| 60 | 34.38 | 15.45 | 15.36 | 10.32 |
| 65 | 33.58 | 14.87 | 14.58 | 9.82 |
| 70 | 32.59 | 14.78 | 14.30 | 9.52 |
| 75 | 31.39 | 14.08 | 13.96 | 9.04 |
| 80 | 30.37 | 13.94 | 12.44 | 8.80 |
| 85 | 29.32 | 13.55 | 12.13 | 8.53 |
| 90 | 28.62 | 13.35 | 11.93 | 8.14 |
| 95 | 27.87 | 13.13 | 11.23 | 8.08 |
| 100 | 26.89 | 13.05 | 11.35 | 7.76 |
| ***Medium walking speed (1.4 m/s)*** | | | | |
| 10 | 85.98 | 41.75 | 49.74 | 25.59 |
| 15 | 80.99 | 32.68 | 43.73 | 19.82 |
| 20 | 75.43 | 30.29 | 43.20 | 16.89 |
| 25 | 71.62 | 26.36 | 41.12 | 14.84 |
| 30 | 66.49 | 24.74 | 37.49 | 13.24 |
| 35 | 64.37 | 23.45 | 36.34 | 12.45 |
| 40 | 61.39 | 23.50 | 33.73 | 11.33 |
| 45 | 57.63 | 21.92 | 31.49 | 10.53 |
| 50 | 56.12 | 22.20 | 32.64 | 9.92 |
| 55 | 53.46 | 21.05 | 28.82 | 9.40 |
| 60 | 52.19 | 21.00 | 28.23 | 9.02 |
| 65 | 50.20 | 20.34 | 26.46 | 8.49 |
| 70 | 48.72 | 20.23 | 26.72 | 8.43 |
| 75 | 46.97 | 19.98 | 24.55 | 7.81 |
| 80 | 45.78 | 19.49 | 23.39 | 7.51 |
| 85 | 44.22 | 19.27 | 23.17 | 7.27 |
| 90 | 43.16 | 18.46 | 22.38 | 7.08 |
| 95 | 41.59 | 18.61 | 20.97 | 6.86 |
| 100 | 41.28 | 18.59 | 20.62 | 6.55 |
| ***Fast walking speed (1.8 m/s)*** | | | | |
| 10 | 77.89 | 36.69 | 34.39 | 25.51 |
| 15 | 70.91 | 27.37 | 31.01 | 19.84 |
| 20 | 65.64 | 24.22 | 27.40 | 16.71 |
| 25 | 62.32 | 23.08 | 24.49 | 14.71 |
| 30 | 56.60 | 21.04 | 22.00 | 13.36 |
| 35 | 53.98 | 20.13 | 21.86 | 12.31 |
| 40 | 51.97 | 19.09 | 20.41 | 11.39 |
| 45 | 49.24 | 18.68 | 18.88 | 10.47 |
| 50 | 46.71 | 17.72 | 18.59 | 10.02 |
| 55 | 44.51 | 16.82 | 17.09 | 9.42 |
| 60 | 42.88 | 16.52 | 17.07 | 8.91 |
| 65 | 41.89 | 16.60 | 16.27 | 8.72 |
| 70 | 40.42 | 15.85 | 15.32 | 8.18 |
| 75 | 39.07 | 16.09 | 14.79 | 7.97 |
| 80 | 38.21 | 15.57 | 14.61 | 7.62 |
| 85 | 36.56 | 14.75 | 13.70 | 7.35 |
| 90 | 35.26 | 14.96 | 12.90 | 7.08 |
| 95 | 34.33 | 14.60 | 12.77 | 6.82 |
| 100 | 34.10 | 14.70 | 12.91 | 6.58 |

#### Within session test-retest reliablity

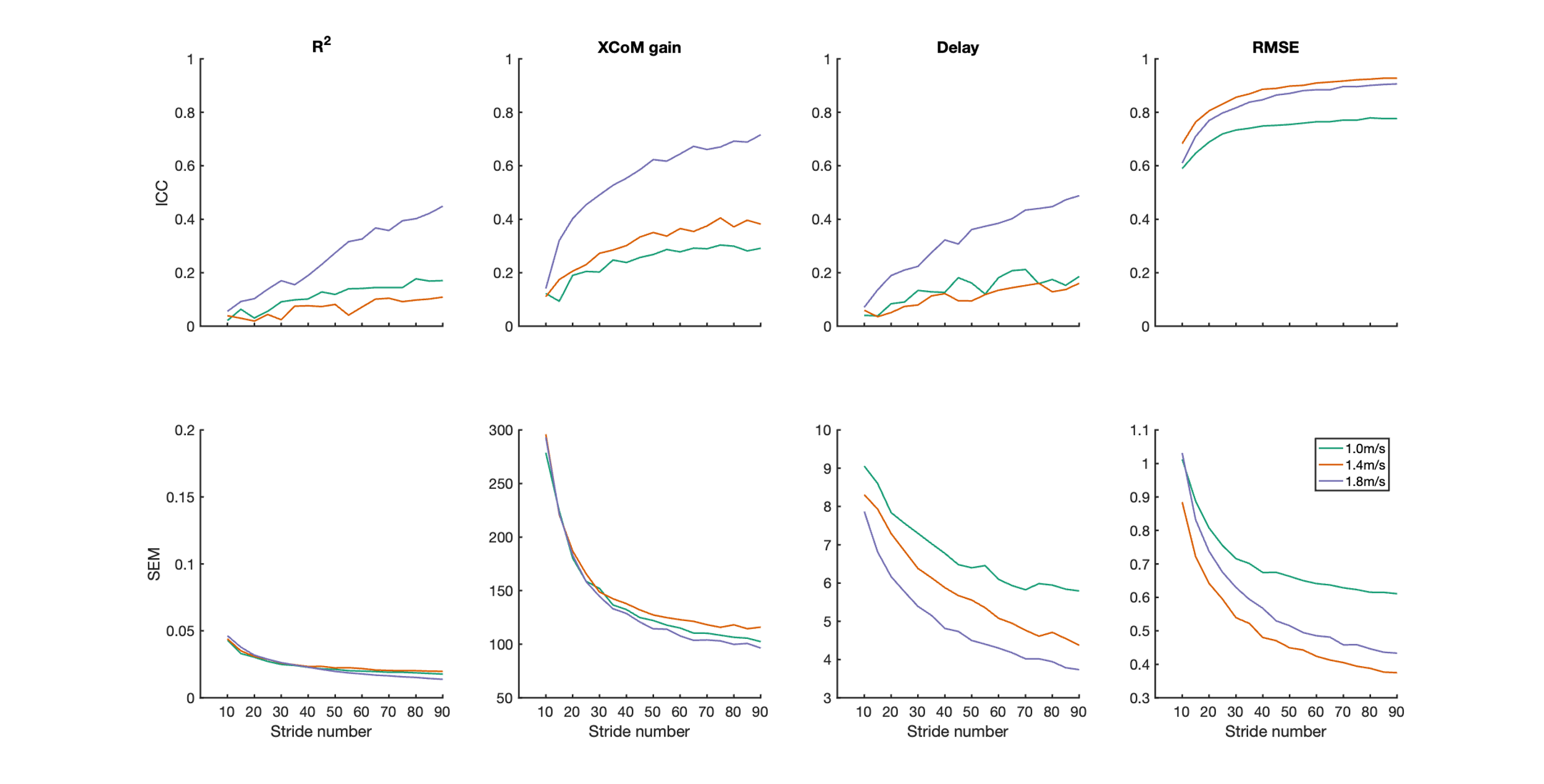

Figure S8 Reliability of the ground reaction force model metrics in the anteroposterior direction including R2, XCoM gain, delay and RMSE as a function of number of strides analyzed for three walking speeds, expressed as upper row: intraclass correlation coefficients (ICC) and lower row: standard measurement error (SEM).
